# A Model for Energetic Metabolism in Ammonia-Oxidizing Archaea

**DOI:** 10.64898/2026.12.19.775461

**Authors:** Logan H. Hodgskiss

## Abstract

Ammonia-oxidizing archaea (AOA) are a rare example of archaea that have spread to a wide variety of oxic and moderate environments. In addition to this unusual ubiquity, they play a key role in the nitrogen cycle which has consequently made them a highly environmentally relevant topic, particularly in the context of nitrogen management in agricultural soils. Even so, very little is known regarding how AOA harness the energy gained from their primary metabolism and use it to fuel both growth and carbon fixation. To address many of these open questions, complexome results from native protein gel electrophoresis of the two distantly related AOA species, *Nitrososphaera viennensis* and *Nitrosocaldus cavascurensis,* were integrated with comparative genomics from 43 well-studied and near complete genomes to identify a set of core membrane complexes that would facilitate the transfer of electrons into the cell. Functional genomic data from various studies and observations from pure cultures, including high abundance of F_420_ identified through autofluorescence, were then used to identify abundant and/or conserved electron carriers to complete the model. The results illustrate a highly conserved pathway utilizing blue copper proteins in the pseudo-periplasm, intercellular ferredoxins, a novel and conserved membrane complex, and the use of highly abundant intracellular F_420_ as a reservoir for balancing reducing equivalents. A comparison of the final model with what is known in ammonia-oxidizing bacteria (AOB) clearly illustrates how each clade is shaped by the fundamental differences in the two domains of life in which this energetic metabolism arose.

## Introduction

Archaea represent a diverse domain of life that has challenged many long-standing assumptions in microbiology since their discovery. With informational machinery sharing a common origin and many homologies with that of Eukaryotes and metabolic flexibility more akin to Bacteria, they offer a unique system for studying fundamental biological questions. Initially, they were strongly associated with extreme environments and metabolisms, but the last decades have proven that some clades are also widely distributed in aerobic, moderate environments. The most well-studied example of this is ammonia-oxidizing archaea (AOA) within the archaeal phylum Thermoproteota (GTDB taxonomy [1], used throughout; formerly classified as Thaumarchaeota [2], currently as Nitrososphaerota, in NCBI). These archaea have been found to be highly abundant in soil [3, 4], freshwater, and marine systems [5] as well as inhabiting typical extreme environments such as hot springs [6, 7], arctic soil [8, 9], and other unusual habitats such as human skin [10]. Not only are they widely distributed, but they are also a monophyletic clade that plays a critical role in the nitrogen cycle by performing the first step of nitrification, ammonia oxidation, as their key energetic metabolism.

Their role in nitrification, along with their bacterial counterparts ammonia-oxidizing bacteria (AOB) and comammox, has made them critical to understand due to the significant imbalance in the nitrogen cycle driven by human activity [11] and the large amounts of nitrous oxide, a potent greenhouse gas, that is a by-product of their metabolism [12–14]. Because of this, many efforts have been made to selectively inhibit these organisms through the use of both synthetic and biological nitrification inhibitors [15, 16]. While this is a promising approach, efforts to develop new NIs, particularly for AOA, are largely hindered by the current lack of knowledge surrounding their primary metabolism.

The isolation of the first AOA, *Nitrosopumilus maritimus* [17], clearly showed an energetic dependence on the oxidation of ammonia to nitrite for energy initiated by the ammonia monooxygenase complex (AMO), which has held true for all subsequently isolated strains. Since then, many other aspects of their metabolism have been clarified. Most notably, a reliance on the fixation of carbon through a modified 3-hydroxypropionate/4-hydroxybutyrate carbon fixation cycle that utilizes NADPH as its primary reducing equivalent [18]. Nevertheless, a foundational model for how nitrification is driving carbon fixation has not yet been established. A model describing this would need to be able to answer three fundamental questions: 1.) How are electrons introduced to the terminal oxidase to create a proton gradient? 2.) How are electrons introduced to the quinone pool within the membrane? and 3.) How are electrons transferred from the quinone pool in the membrane to NADPH inside of the cell?

All of these open questions (Fig. 1) require an understanding of the primary membrane complexes that are crucial for AOA. Therefore, previous data generated from two distantly related AOA species, *Nitrososphaera viennensis* [19, 20] and *Nitrosocaldus cavascurensis* [6], were used to identify abundant and conserved membrane complexes. Additionally, existing transcriptomic and proteomic datasets were combined with comparative genomics to identify the most likely electron carriers that interact with crucial energetic complexes. The resulting model offers an explanation for how nitrification is connected to carbon fixation and is directly compared to what is known in ammonia-oxidizing bacteria.

**Figure 1.**
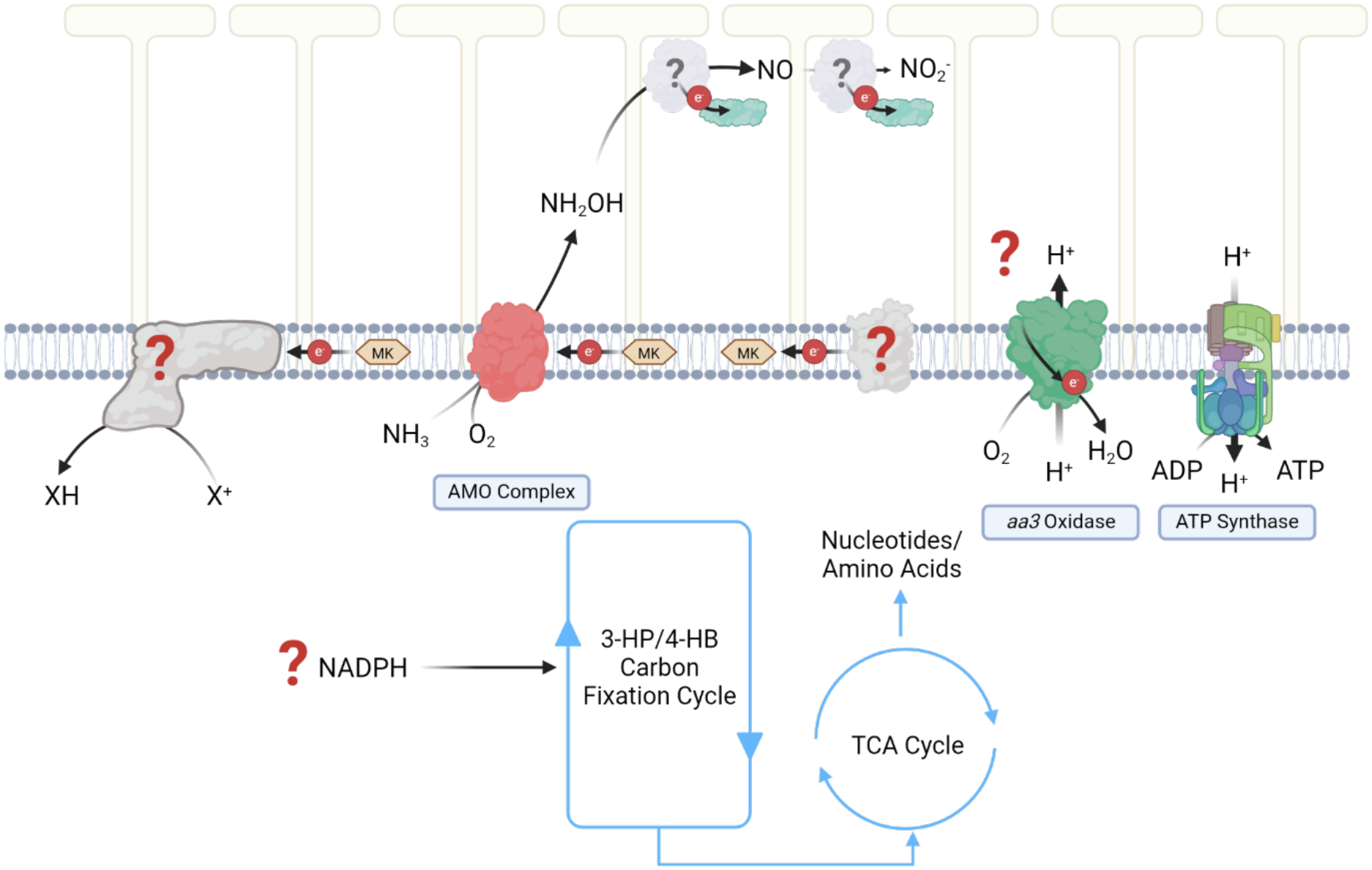
Unknown mechanisms in the transfer of electrons in ammonia-oxidizing archaea. Grey question marks represent unknowns in the core ammonia oxidation process. Red question marks represent unknowns in the transfer of electrons. Created in BioRender. Hodgskiss, L. (2027) https://BioRender.com/2qa1jly.

## Methods

### *Complexome Analysis of* Nitrososphaera viennensis *and* Nitrosocaldus cavascurensis

Complexome data for *Nitrososphaera viennensis* and *Nitrosocaldus cavascurensis* were used from previously published data investigating the ammonia monooxygenase complex in archaea [21]. In brief, blue native polyacrylamide gel electrophoresis (BN-PAGE) was carried out using membrane fractions from each species. From the BN-PAGE gels, 22 strong bands from *N. viennensis* and 27 strong bands from *N. cavascurensis* were excised from the gel [21] and analyzed using mass spectrometry. Detected proteins from each species were sorted by total iBAQ abundance across all bands and putative complexes were investigated starting from the most abundant proteins. In each species, a minimum of 30 complexes were identified and was continued until the at least 95% of all protein intensities were accounted for. Complexes were identified by identifying an abundant protein (identified as “core” in supplementary Dataset S1) and investigating potential additional subunits using three criteria: 1.) correlation with other proteins within the gel; 2.) genomic synteny with likely complex candidates; and 3.) inference from high confidence annotations. At least one of these criteria needed to be met for proteins to be assigned to a complex. If no criteria were met, the protein was considered a single protein or homopolymeric membrane complex.

For correlation analysis, only the top 50% of detected proteins were used. Each protein was correlated with every other using the Kendall method with complete observations from the core R [22] package. *P* values were adjusted using the Benjamini-Hochberg method. Proteins were then filtered for a Kendall rank correlation coefficient (tau) greater than 0.8 and an adjusted *P* value < 0.001.

Syntenic genes with annotations supporting a plausible role in a membrane complex (i.e., either annotated as belonging to a known complex or containing features, such as metal binding, that would plausibly contribute) and genes in different parts of the genome that are inferred to form a complex from annotation information were manually plotted and included in a complex if they showed comparable gel patterns even if the tau correlation was below 0.8.

Each potential candidate for forming a complex with the core proteins was manually plotted and visually checked. Proteins with a high tau but with a clearly different pattern were excluded but marked in Dataset S1. All proteins included in a complex can be found in Dataset S1 along with the corresponding reasons for their inclusion (correlation, synteny, or annotation).

### Comparative Genomics

Homologous and conserved genes within ammonia-oxidizing archaea were identified using OrthoFinder v3.1.4 [23, 24]. In a first analysis, 33 complete genomes were recovered form NCBI and used for the analysis. Following, this the analysis was refined by defining the correct species tree structure [25, 26] with the genus *Nitrosocaldus* as the outgroup. Finally, 10 additional species were added representing well-known or studied strains that do not have closed genomes, bringing the total species to 43. A list of all included species and results can be found in Dataset S2. When available, RefSeq annotations were used over GenBank. To account for errors in genome assemblies, genes were considered to be conserved if found in 42 of the 43 species to account for possible errors from genome assembly.

### Identification of Conserved Membrane Complexes

Abundant and conserved membrane complexes in AOA were identified combing the following criteria: 1.) The complex was found within the top 30 complexes by abundance in both *N. viennensis* and *N. cavascurensis*, and 2.) at least one subunit was found to be conserved across all tested AOA strains.

### Transcriptomic and Proteomic Abundance of Genes of Interest

Previous transcriptomic [27–29] and proteomic [27, 30, 31] datasets from AOA were used to identify highly expressed genes and proteins. In each case, only control samples were used for analysis. To compare across datasets, genes or proteins were sorted by abundance and assigned a percentile rank (i.e., a percentile of 90% represents a gene or protein that is more abundant than 90% of detected genes or proteins). In main figures, RNA from *N. viennensis* was taken from Dreer et al. [28] (5 replicates) and proteins from Cho et al. [30] (3 replicates), taken from the same samples. Protein abundance for *N. cavascurensis* were taken from Cho et al. [30].

### Identification of Copper Proteins, Ferredoxins, and F_420_ Proteins in N. viennensis and N. cavascurensis

Protein families and domains were identified with protein files (protein.faa) from *N. viennensis* (NCBI assembly GCF_000698785.1) and *N. cavascurensis* (NCBI assembly GCF_900248165.1) using InterProScan-5.78-109.0 [32, 33].

Interpro accessions for copper proteins, ferredoxins, or proteins interacting with F_420_ were identified by searching the Interpro database for the terms “copper”, “ferredoxin”, and “F_420_ or F_420_H_2_”. Accessions for these groups were then screened against the InterProScan results for *N. viennenisis* and *N. cavascurensis*.

Copper proteins were manually screened for blue copper domains, plastocyanin domains, or uncharacterized copper domains in each species and excluded multicopper oxidases and proteins belonging to known complexes. Cellular localization (i.e. membrane or possible excretion) was determined for selected copper proteins using Phobius [34] to detect transmembrane helices SignalP 6.0 [35] for the presence of a signal peptide.

Ferredoxin and F_420_ proteins were filtered for proteins that were fully conserved across all 43 species and sorted by proteomic abundance. After excluding proteins with reliable alternative functions, four conserved and highly abundant ferredoxin orthogroups were identified. After excluding proteins involved in F_420_ biosynthesis and proteins comprising Complex I, three conserved F_420_ orthogroups were identified. The most abundant protein in each orthogroup was chosen to represent the orthogroup.

One conserved orthogroup for the transfer of electrons from ferredoxin to NADPH and one conserved orthogroup for the transfer of electrons between NADPH and F_420_H_2_ was also identified across all AOA species.

### Visualization of F_420_ in Cultured Ammonia-Oxidizing Archaea

AOA strains were imaged using phase contrast light microscopy and F_420_ autofl`uorescent images were taken with a standard Nikon fluorescent filter cube for 4’,6-diamidino-2-phenyldole (DAPI). Images of *Nitrosocaldus cavascurensis* [6] (planktonic, 100x), *Nitrosospheara viennensis* EN76 [19] (immobilized on slide in agarose, 100x), *Nitrosocosmicus franklandianus* [36] (biofilm, 100x), *Nitrosotalea sinensis* [37] (biofilm,100x), *Nitrosopumilus maritimus* [17] (biofilm, 100x), and *Nitrosopumilus adriaticus* [38] (biofilm, 100x) represent pure cultures. ‘*Candidatus* Nitrosocosmicus epidermidis’ [10] (planktonic, 60x) and ‘*Candidatus* Nitrosocosmicus arcticus Kfb’ [39] (planktonic, 60x) were taken from enrichment cultures.

## Results

### Complexome and Comparative Genomics Reveal a Core Membrane Assembly in AOA

Seventeen complexes were identified to be highly abundant in the membrane fractions of both *N. viennensis* and *N. cavascurensis* and conserved across all AOA species (representing two distinct families (*Nitrososphaeraceae* and *Nitrosocaldaceae,* respectively; GTDB taxonomy) (Fig. 2) with two exceptions: the S-layer complex, which is not present in the *Nitrosocosmicus* genera [40], and ammonium transporters, which are present in all species [41] but represented by at least two different orthogroups that are not conserved in all species. Because of the unique circumstances of each, both of these categories were included among the conserved protein complexes. Regarding the S-layer, the only conserved protein subunit (outside of the genus *Nitrosocosmicus*) was SlaB, the component integrated into the membrane itself. The component constructing the lattice, SlaA, appears to be differ greatly among the various species, likely reflecting the differing environments that AOA inhabit. Additionally, a third putative subunit was found in *N. viennensis* (NVIE_013530). This protein was strongly correlated with SlaA, suggesting it could be involved in the S-layer within the *Nitrososphaera* genus. However, this protein is also conserved across all species, even those without an S-layer, which could also point toward a more general structural membrane function.

**Figure 2.**
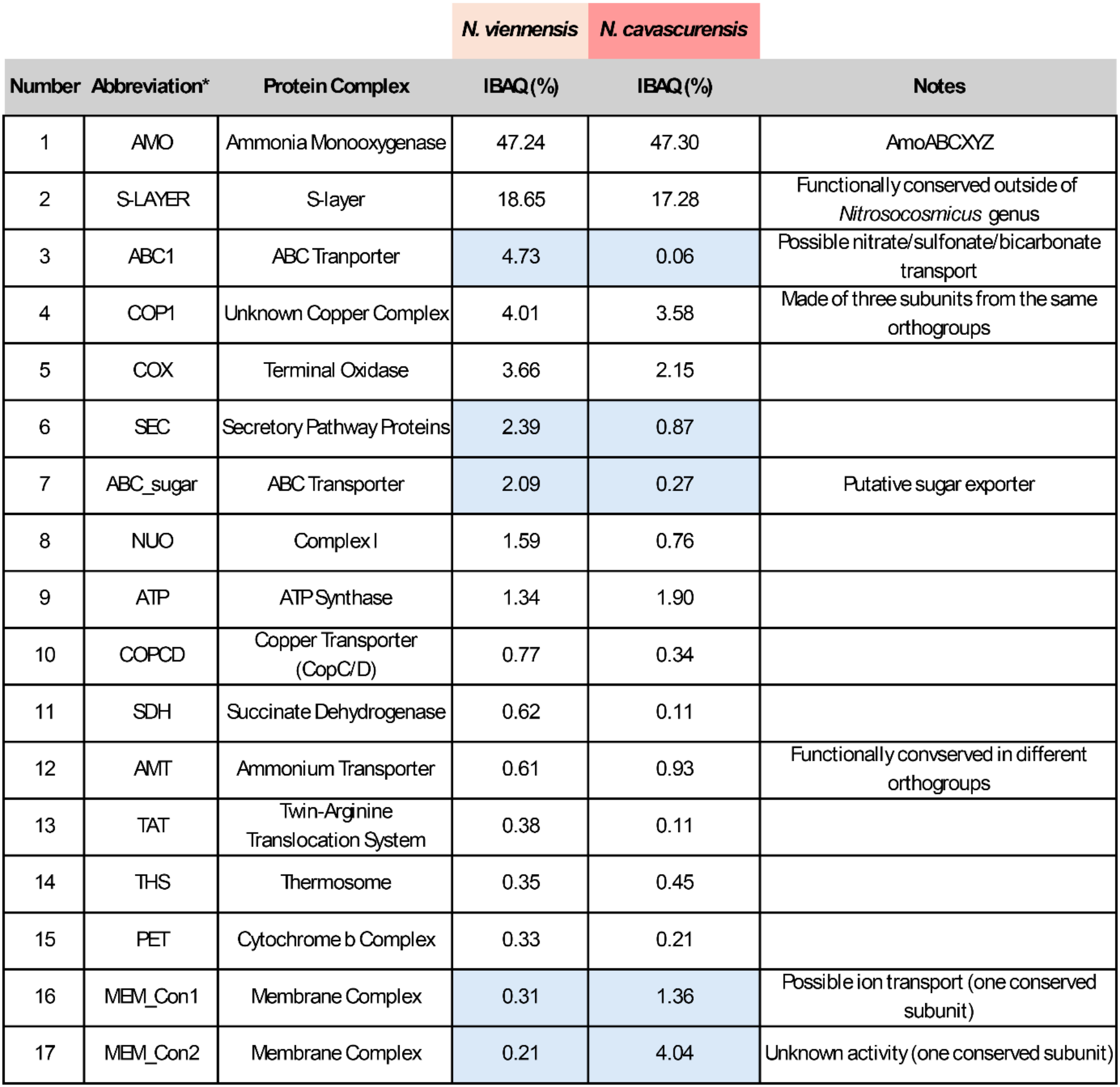
Conserved and abundant membrane complexes in ammonia oxidizing archaea. Listed complexes are found in the 30 most abundant complexes of *N. viennensis* and *N. cavascurensis* from former blue native polyacrylamide gel electrophoresis [21]and additionally contain at least one subunit conserved in all AOA with the exception of the S-layer and ammonium transporters. Complexes are ordered from highest to lowest abundance based on total iBAQ abundance of *N. viennensis*. Complexes highlighted in blue indicate complexes with large differences in abundance between *N. viennensis* and *N. cavascurensis*.

In both species the most abundant complex by far was the archaeal ammonia monooxygenase (AMO) complex consisting of 6 subunits [21] (Fig. 2). As expected, the proteinaceous S-layer also represented a large fraction in each species. The primary electron transfer complexes (Complex I, succinate dehydrogenase, cytochrome *b* oxidase, the terminal oxidase, and ATP synthase) were present at similar levels in both species, with the terminal oxidase being largely the most abundant. Both also contained CopC/D, a complex previously implicated in copper acquisition of AOA [29] within their most abundant complexes.

In both species, conserved membrane complexes of unknown function were also detected within the top 30 abundant complexes. Notably, the fourth most abundant complex in both species is made up of three subunits, one of which is a blue copper protein (Fig. 2, COP1). In both species, all three subunits are found in different regions of the genome but belong to the same respective orthogroups.

Several of the conserved complexes were found in both species, but with largely different abundances. Two of these are represented by ABC transporters, both of which are much more abundant within the *N. viennensis* complexome. The first (ABC1) is a putative bicarbonate transporter (3^rd^ most abundant complex in N. viennensis) and the second (ABC_sugar) (7^th^ most abundant in N. viennensis) is a putative sugar exporter that was previously theorized to respond to oxidative stress within the pseudo-periplasm [31]. Differences in ABC1 could represent unique strategies for obtaining bicarbonate for growth or the use of an alternative transport system by *N. cavascurensis*. The difference in the sugar transporter, however, could be reflective of the different oxygen concentrations used for gassing during reactor growth (∼20% (air) for *N. viennensis*; 10% for *N. cavascurensis*) [21]. A higher oxygen concentration in *N. viennensis* could lead to more reactive oxygen species stress within the psueudo-periplasm that could be partially relieved through the export of sugars such as trehalose [31]. Another notable difference was the abundance of the secretory pathway system (6^th^ most abundant in N. viennensis) which was again higher in *N. viennensis* and could be correlated with the larger variety of blue copper proteins in need of transport that are found within the genome.

Complexes more abundant in *N. cavascurensis* were represented by two unknown membrane complexes (MEM_Con1 and MEM_Con2). Each species also contained some highly abundant complexes that were not universally conserved (Dataset S1).

### Blue Copper Proteins Serve as Integral Components of Electron Transfer Complexes

A closer look at critical electron transferring complexes revealed a high reliance on blue copper proteins. This was most exemplified within the cytochrome *b* complex (Fig. 3A). In many other organisms, this complex is represented by either the cytochrome *bc_1_* complex or the cytochrome *b_6_f* complex. As AOA do not encode for cytochrome *c* [42], their architecture resembles that of the cytochrome *b_6_f* complex as they contain PetB (encoding for cytochrome *b/b_6_*) and PetC (encoding for the Rieske 2Fe-2S center). However, they do not appear to contain a subunit for PetA (encoding for the cytochrome *f*). From this analysis, this appears to be replaced by the presence of two additional blue copper proteins. In *N. viennensis*, one of these is syntenic with PetB and PetC (NVIE_002600) and the other was identified through correlation analysis (NVIE_003430). When plotted NVIE_002600 follows a pattern similar to PetC while NVIE_003430 closely matches the pattern observed in PetB. While the corresponding homologues were not identified through synteny or correlation in *N. cavascurensis*, plotting their relative abundance reveals a consistent pattern: NCAV_0846 closely follows the pattern observed with PetB while NCAV_0195 is more aligned with PetC. Although NCAV_0195 is not directly syntenic with PetB and PetC, it is still found relatively close in the genome (four genes away).

**Figure 3.**
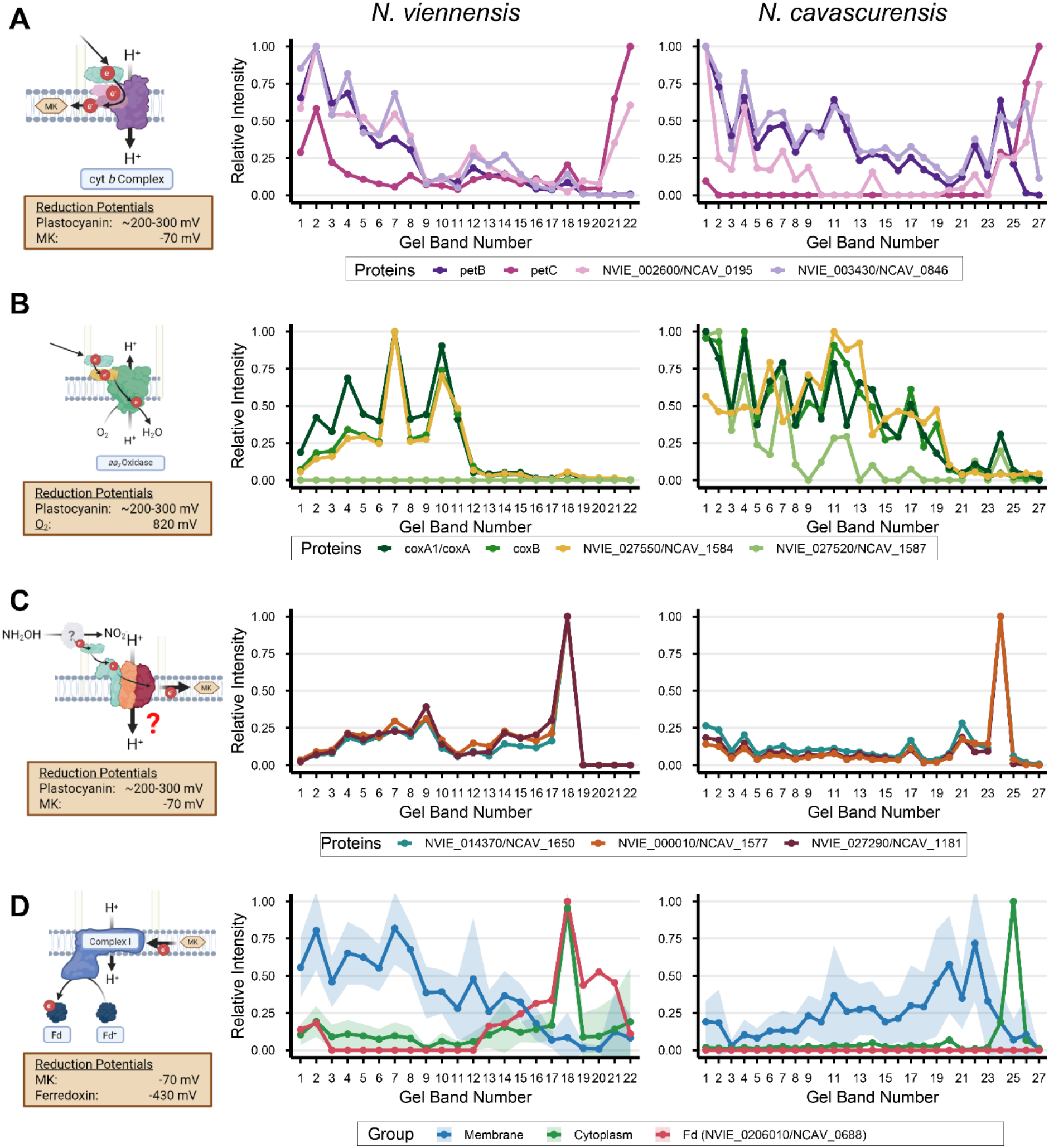
Known and putative energetic complexes in ammonia-oxidizing archaea identified via blue native polyacrylamide gel electrophoresis (BN-PAGE). Identified complexes and their potential subunits are shown for **A.)** the cytochrome *b* complex, **B.)** the terminal oxidase, **C).** an unknown complex containing a blue copper protein (NVIE_014370/NCAV_1650), and **D.)** Complex I. Plots represent relative abundance of iBAQ normalized intensities for individual subunits. In each plot, subunits are plotted form the top of the BN-PAGE gel to the bottom from left to right. Colors represent subunits belonging to the same orthogroups in both *N. viennensis* and *N. cavascurensis*. Individual lines for Complex I (D) represent averages of membrane subunits (blue) and cytoplasmic subunits (green) with shaded regions representing standard deviations. The red line is not integral to the complex but a putative interaction partner. Parts of figure made with BioRender.

A similar trend was also found within the terminal oxidase (Fig. 3B). The known primary genes for this complex are CoxA and CoxB, both of which are closely correlated in both species, but are also syntenic with two blue copper proteins. One of these was highly correlated with CoxB in *N. viennensis* (NVIE_027550), and while its homolog did not pass the correlation test in *N. cavascurensis*, it also exhibited a pattern consistent with the known subunits (NCAV_1584). The other subunit (NVIE_027520/NCAV_1587) was not detected in *N. viennensis* and showed a weak pattern in *N. cavascurensis*. However, *in silico* digestion revealed that this protein is too small to reliable detect, thus explaining its absence in *N. viennensis* and spotty appearance in *N. cavascurensis*.

In addition to these well-known complexes, an unknown complex (COP1 in Fig. 2) containing a highly abundant membrane bound blue copper protein was also identified (Fig. 3C). This was especially striking as both species had exactly three subunits that belong to the same respective orthogroups. Furthermore, these genes are not syntenic in either species, although one in *N. viennensis* (NVIE_027290) is syntenic with *amoA* and *amoX* in the genome. The high correlation, abundance, and conservation across AOA imply an important membrane function that has yet to be identified.

### Pseudo-periplasmic Electron Carriers are Species Specific Blue Copper Proteins

An analysis of blue copper proteins was undertaken to identify conserved proteins that may serve as electron carriers within the pseudo-periplasm (Fig. 4). When discounting blue copper proteins that were clearly integral to membrane proteins, there was not a single orthogroup that was conserved in all AOA and highly abundant in both *N. viennensis* and *N. cavascurensis* (Fig. 4B). This becomes especially clear when looking at the results for *N. cavascurensis*. While there are highly conserved and abundant blue copper proteins, they are all accounted for in the membrane complexes of *N. cavascurensis*. Of the remaining blue copper proteins, while some are highly abundant, they are not universally conserved (Fig. 4B). Additionally, while both species exhibit blue copper proteins of overlapping orthogroups, the expression of these orthogroups is not consistent, i.e., each is highly expressing distinct orthogroups.

**Figure 4.**
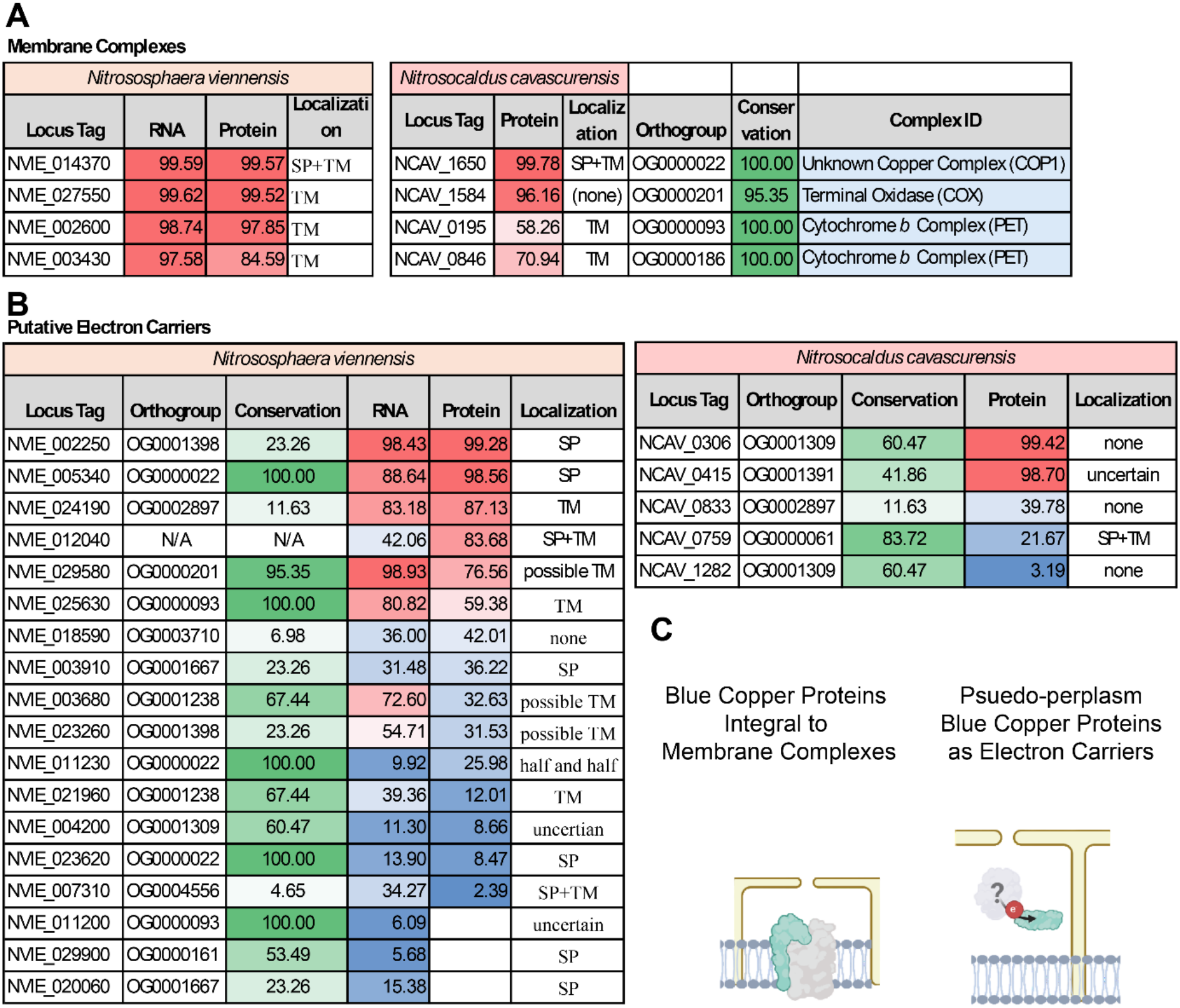
Blue copper proteins found in *N. viennensis* and *N. cavascurensis*. **A.)** Blue copper proteins that were found to be integral subunits of membrane bound complexes in blue native gel electrophoresis. **B.)** Additional blue copper proteins found within the genomes of *N. viennensis* and *N. cavascurensis*. **C**.) Illustrative examples of blue copper proteins as integral membrane complex subunits and free electron carriers in the pseudo-periplasm. RNA and protein columns represent percentile abundance from respective transcriptomic and proteomic datasets and are colored from high abundance (red) to low abundance (blue). Conservation is based on analysis of 43 genomes and colored from fully conserved (dark green) to lowly conserved (white). Localization indicates predictions for signal peptides (SP) and transmembrane helixes (TM). Genes/proteins with a locus tag but no orthogroups represent genes found in GenBank annotations that are not included in RefSeq annotations (used for orthogroups analysis). Parts of figure made with BioRender.

It should also be noted that there are far more potential blue copper proteins within *N. viennensis* as compared to *N. cavascurensis* (Fig. 4B). This could be reflective of the differing environments of the two species and the presence of a semi-permeable S-layer. As a soil organism with an S-layer, *N. viennensis* likely encounters a variety of environments that can greatly influence the pseudo-periplasmic space and has therefore evolved a variety of blue copper proteins to assist in electron transfer. For example, NVIE_024190 is not highly conserved but has previously been observed to be highly responsive to stress [27]. On the other hand, *N. cavascurensis* likely experiences less environmental fluxes in a hot spring environment which may not have necessitated an expansion of blue copper proteins. However, due to the small protein length of many of these proteins, a much more thorough bioinformatic analysis should be undertaken to fully resolve the evolutionary history of these proteins to verify this hypothesis.

### Ferredoxin is the Likely Electron Acceptor for Reverse Complex I in AOA

Unlike the pseudo-periplasmic electron carriers, the putative intracellular electron carriers exhibit a higher level of conservation and similar abundance in both species. Four highly abundant and conserved ferredoxin orthogroups were identified. All could be potential candidates for electron transfer from Complex I (Fig. 5A). Most compellingly, NVIE_020610/NCAV_0688 (OG0000065) shares a distant amino acid similarity with NuoI, the final cytoplasmic electron transfer subunit of Complex I. In support of ferredoxin as the primary electron acceptor for Complex I, a conserved and highly abundant protein was identified that would transfer electrons to NADPH (Fig. 5B), the primary reducing equivalent for the carbon fixation cycle. Within *N. viennensis*, this protein was also found to have a vaguely similar pattern with the cytoplasmic subunits of Complex I (Fig. 3D), although it did not meet the correlation requirements. The homologous protein in *N. cavascurensis* was not detected within the complexome.

**Figure 5.**
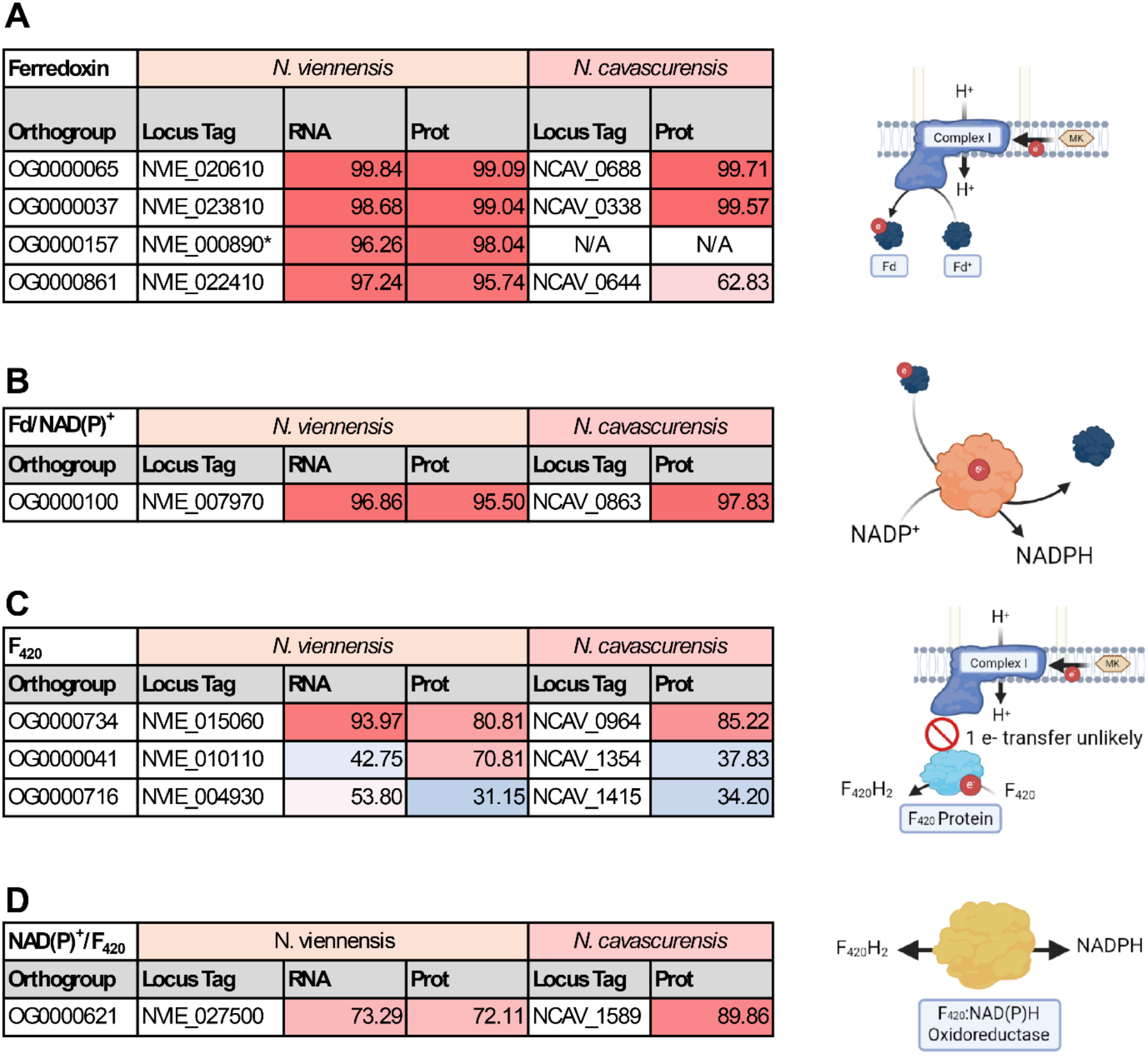
Conserved ferredoxin and F_420_ proteins in ammonia-oxidizing archaea. **A.)** The four most abundant and fully conserved ferredoxin orthogroups in ammonia-oxidizing archaea that have the potential to interact with Complex I. **B.)** Conserved orthogroups predicted to transfer electrons from reduced ferredoxin to NADPH. **C.)** Three fully conserved orthogroups predicted to interact with F_420_ that are also not predicted to be involved in F_420_ synthesis or in membrane complexes. All three are predicted to perform 2 e^-^ hydride transfers. **D.)** Conserved orthogroups predicted to transfer electrons between F_420_ and NADPH. RNA and protein columns represent percentile abundance from respective transcriptomic and proteomic datasets and are colored from high abundance (red) to low abundance (blue). Protein abundance for orthogroups OG0000157 was not extracted for *N. cavascurensis* as it is missing in the GenBank annotation used for analysis, although a homolog was found in the RefSeq annotation. Parts of figure made with BioRender.

Within archaea, there is also the possibility for F_420_ to serve as the electron acceptor for reverse activity of complexes related to Complex I [43]. Additionally, F_420_ is found to be highly abundant in cultivated AOA species (Fig. 6). Three candidate orthogroups for interacting with F_420_ were identified in all AOA, with one being highly abundant in both species (Fig. 5C). In addition, a strong candidate was also found that could be capable of electron transfer between F_420_H_2_ and NADPH (Fig. 5D). While intriguing, a closer look at all three candidate F_420_ proteins showed structures consistent with a hydride transfer of 2 electrons. This was primarily indicated by the presence of a binding domain for F_420_, but not a second domain for FAD or FMN that would be able to facilitate the one electron transfer needed when interacting with NuoI of Complex I. For this reason, it is most likely that electrons are transferred to ferredoxin, and not to F_420_, followed by a quick and successive transfer to NADPH.

**Figure 6.**
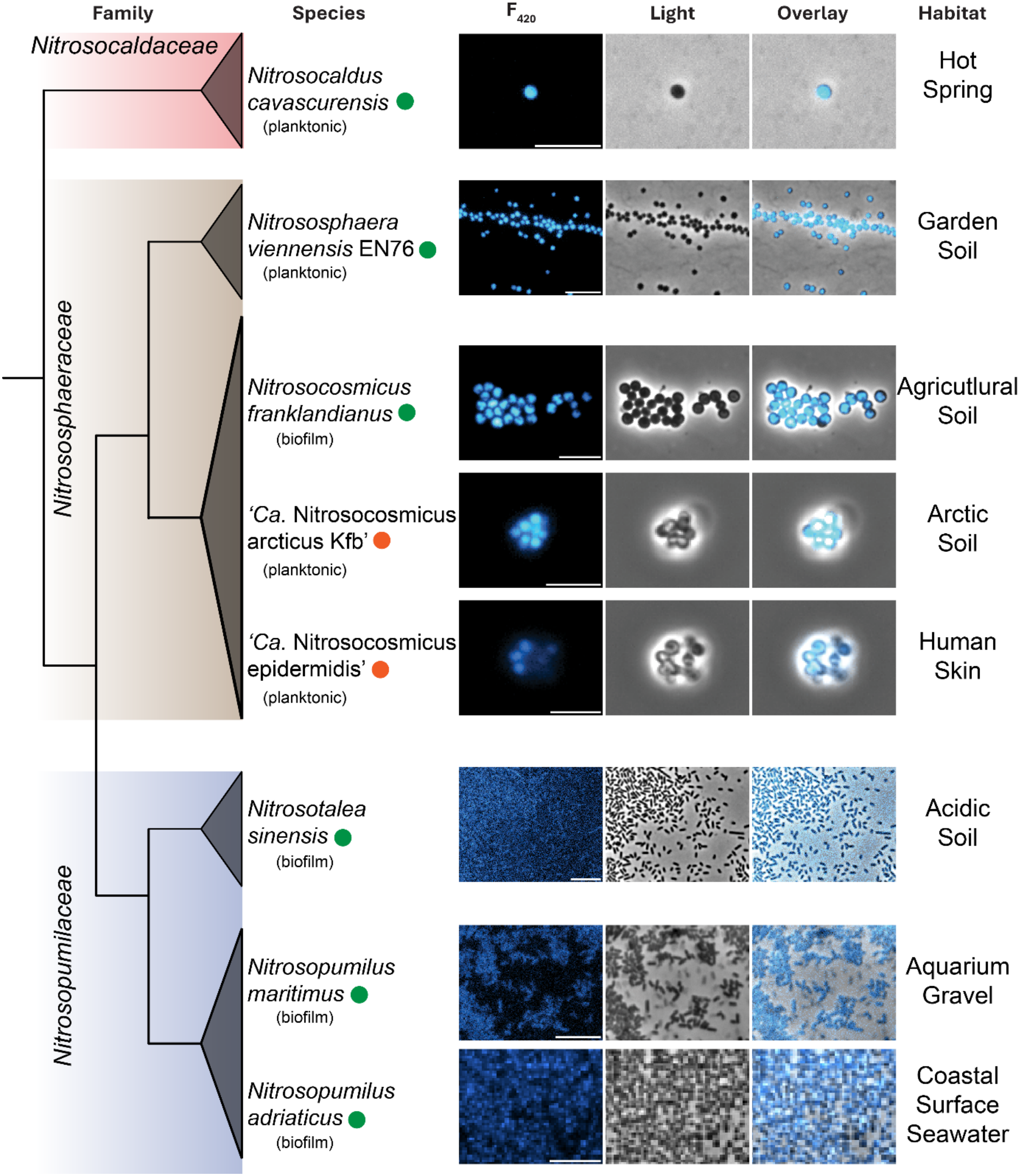
Visualization of F_420_ autofluorescence in cultivated ammonia-oxidizing archaea strains. Green dots represent pure culture strains used for imaging. Orange dots represent enrichment cultures used for imaging. All scale bars represent 5 µm. Microscopy photo credit: Dr. Maximilian Dreer.

## Discussion

### Connecting Ammonia Oxidation to Carbon Fixation in Ammonia-Oxidizing Archaea

The primary goal of this study was to establish a framework for understanding how electrons from ammonia oxidation are integrated into the energy generation and fixation of inorganic carbon in AOA. To address this, three primary routes for electrons need to be established: 1.) the transfer of electrons to the terminal oxidase to establish a proton motive force (pmf), 2.) the transfer of electrons from the pseudo-periplasm to the menaquinone pool, and 3.) the transfer of electrons form the menaquinone pool into the cell and onto NADPH. Through the presented work, models for each process are accounted for (Fig. 7).

**Figure 7.**
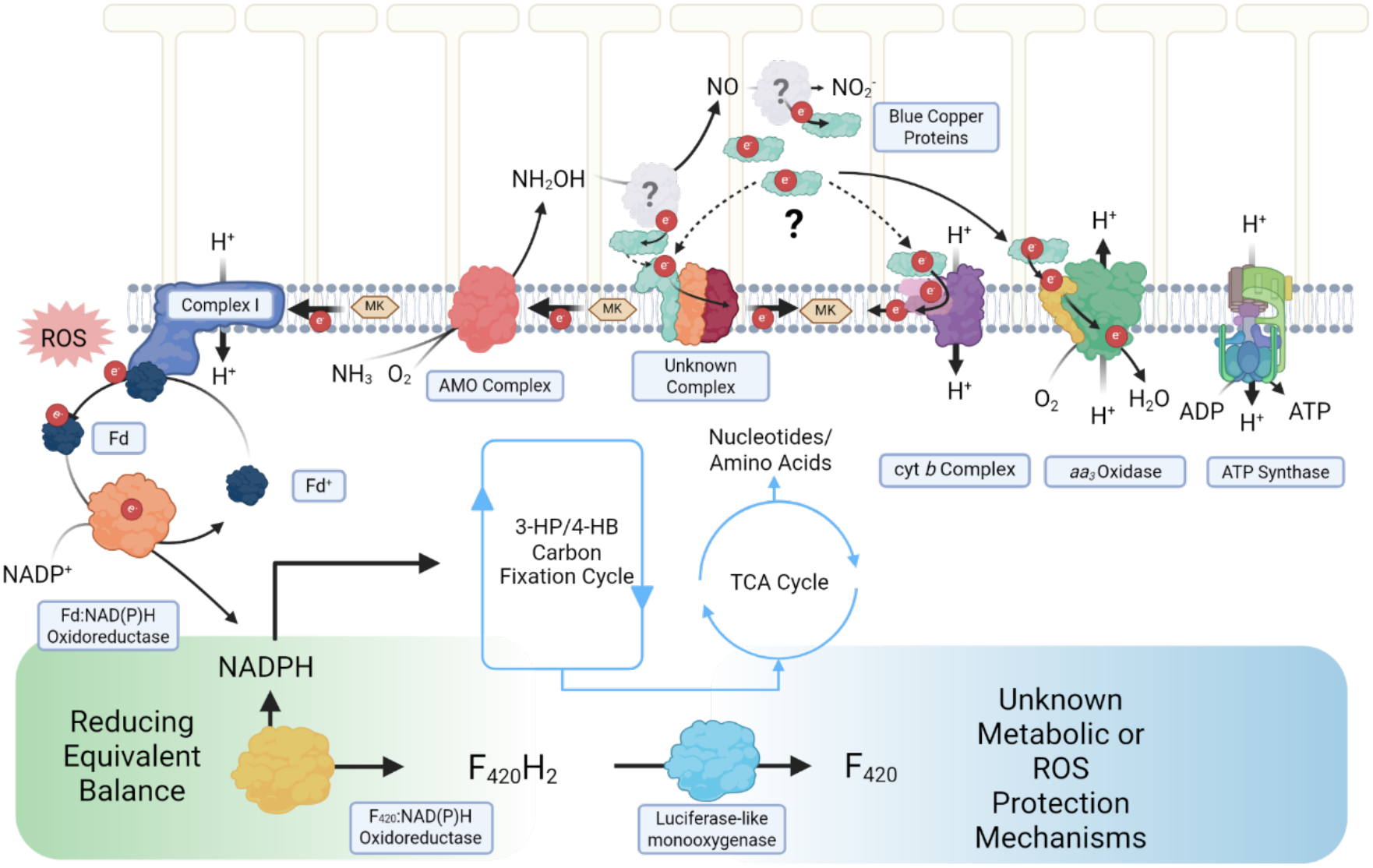
Model of energetic metabolism and electron flow in ammonia-oxidizing archaea. Electrons are represented by red dots. Abbreviations: ROS, reactive oxygen species; Fd, ferredoxing; MK, menaquinone; AMO, ammonia monooxygenase; 3-HP/4-HB, 3-hydroxypropionate/4-hydroxybutyrate; TCA, tricarboxylic acid cycle. Created in BioRender. Hodgskiss, L. (2027) https://BioRender.com/miwx481.

The first route of electrons has already been indicated with previous genomes and comparative analysis [42, 44, 45]. With only one option annotated within the genomes of AOA, the terminal oxidase is almost certainly the type *aa_3_* terminal oxidase, which is strongly supported by its high complexome abundance in both species. In more classical energetic systems, the electrons for the terminal oxidase are supplied directly from the activity of cytochrome *b* complexes. In this scenario, it would be expected that the abundances of the cytochrome *b* complex and the terminal oxidase are similar as they would be acting together. In AOA, this is unlikely as cytochrome *b* complexes represent a much smaller abundance than the terminal oxidase (Fig. 2). It is therefore more plausible that reduced blue copper proteins in the pseudo-periplasm directly donate electrons to the terminal oxidase. This would make the terminal oxidase the primary, if not sole, contributor to the pmf and offers an explanation to its high abundance compared to all other energetic complexes.

While the generation of a pmf seems to be fairly straightforward, the introduction of electrons from the pseudo-periplasm to the quinone pool is not as clear. It has been previously established that AOA primarily rely on menaquinone [46] with a reduction potential of -70 mV. The reduction potential of blue copper proteins in AOA has not been established, but work from a variety of other species [47] would suggest that it is likely +200 mV or higher. Therefore, a transfer of electrons from blue copper proteins to menaquinone would almost certainly require an input of energy, potentially supplied by the pmf. This presents the reverse activity of the cytochrome *b* complex as a potential candidate; a reaction that has been previously observed in other lithotrophic organisms [48]. While intriguing, the abundance of this complex again presents a problem. The menaquinone pool not only represents an intermediate step into transferring electrons into the cell, but is also needed for the necessary input of electrons to drive the reaction of the ammonia oxygenase complex. This would require a large amount of reduced menaquinone that does not seem to align with the relatively low abundance of the cytochrome *b* complex unless it has an unusually high turnover rate.

An alternative could be the abundant yet unknown copper containing complex, COP1. This complex, made up of three individual subunits, is conserved in all AOA and is highly abundant. The use of a metal containing complex to input electrons into the membrane would closely resemble the situation in ammonia-oxidizing bacteria where hydroxylamine dehydrogenase and cytochrome *c_554_* (CycA) interact with a membrane bound cytochrome (*c_m552_*, also known as CycB) to directly transfer electrons into the membrane [49]. A key to this in AOB is the homology of CycB with the NapC family of proteins that can interact with ubiquinone [49]. In AOA, no homology with quinone interacting proteins could be identified. Nevertheless, the high abundance and conservation of this complex is strongly suggestive of a critical role for AOA metabolism. A large difference in AOA would be the need for an input of energy as this process would not be thermodynamically favorable unless the required blue copper protein has a uniquely low reduction potential. This problem is potentially avoided in AOB due to the use of ubiquinone (110 mV) and cytochromes with low reduction potential heme groups. Regardless, based on the current complexome and genomic information, introduction of electrons to the quinone pool is likely mediated by either the cytochrome *b* complex or the unknown copper containing complex (COP1).

The final electron route is the transfer of electrons from menaquinol to NADPH. Earlier genomic analyses identified two possible candidates for the introduction of electrons into the cell: an NADH:dehydrogenase (Complex I) and an alternative dehydrogenase complex [44, 45]. With the advent of more available genomes it is now clear that the alternative complex is not conserved and additionally was not found to be present within the complexome of *N. viennensis*. Therefore, the reverse activity of Complex I is likely fulfilling this function. However, the final acceptor of this reaction is still in question.

Unlike in bacteria, archaea are missing the critical subunits NuoEFG [50] that facilitate the transfer of electrons from one electron Fe-S centers to two electron carriers (i.e. NADH or NADPH). Archaea therefore must rely on either ferredoxin or F_420_ to complete this reaction. Other archaea that utilize F_420_ for this purpose have a unique protein, FpoF [43], that facilitates the transfer of electrons from the Fe-S centers of the quinone dehydrogenase to F_420_. However, no homologous protein could be found in AOA. Additionally, the only proteins with domains associated with F_420_ that do not belong to the synthesis pathway or the dehydrogenase are represented by luciferase-like hydride transferases (LLHT) proteins that presumably perform 2 electron hydride reactions, which would not be compatible with the archaeal Complex I.

The alternative possibility is a ferredoxin that can accept electrons form Complex I. The analysis performed here revealed several highly conserved and expressed ferredoxins. The most highly expressed additionally shows a distant evolutionary relationship to NuoI, the exact subunit of Complex I that it would interact with. The only other ammonia oxidizer known to use ferredoxin in this role is comammox. While comammox has a unique quinone to assist with this (plastoquinone, ∼60 mV), it still used an extra proton pumping subunit to complete the reaction [51]. This extra subunit is not observed in AOA, but the use of menaquinone with a lower reduction potential (-70 mV) would help bridge this energetic gap. In either case, energetic input from the pmf is necessary.

Nevertheless, the use of a 4Fe-4S ferredoxin in an aerobic environment would likely lead to a large amount of reactive oxygen species. It would therefore be advantageous for AOA to transfer electrons from the ferredoxin to NADPH as quickly as possible. This role can easily be fulfilled by the highly conserved and expressed FAD/NAD(P)-binding oxidoreductase protein (Fig. 5B). This route would then close the pathway and finalize the transfer of electrons from ammonia oxidization to the primary reducing equivalent needed for carbon fixation.

### The Role of F_420_ as a Balancing Pool for Reducing Equivalents and Detoxification

With ferredoxin acting as the primary electron acceptor for reverse Complex I, the role of F_420_ is still open for debate. It does not appear to play a direct role in the transfer of electrons from ammonia oxidation to carbon fixation, but its high abundance (Fig. 6) across many strains and conservation for biosynthesis [52] cannot be ignored. The most well known microbial clade that use F_420_ are methanogens which use it as an important reducing equivalent in anaerobic metabolism [53]. However, F_420_ has since been identified in a variety of archaeal and bacterial strains [54]. Of these, one of the most well -studied groups is the genus *Mycobacterium* within Actinobacteria [55]. Both AOA [52] and *Mycobacterium* contain a variety of F_420_ utilizing proteins that help correct damage from oxidative stress. Within *Mycobacterium*, reduced F_420_ is produced via an F_420_ dependent glucose-6-phosphate dehydrogenase within their oxidative pentose phosphate pathway. This reduced F_420_ is then used to correct oxidized quinols using an F_420_H_2_-dependent quinone reductase.

Redox correcting mechanisms and detoxification of reactive oxygen and nitrogen species has also been proposed and extensively evaluated within Abby et al. [52]. AOA do not have an oxidative pentose phosphate pathway [44], and while some strains have a putative F_420_ dependent glucose-6-phosphate dehydrogenase, it is not conserved and is not detectable or is lowly abundant within the proteomes evaluated here (NVIE_013150, Dataset S1). Additionally, AOA lack the F_420_H_2_-dependent quinone reductase to correct quinols. However, F_420_ has been established to have detoxification properties itself through the conversion of nitrogen dioxide (NO_2_) back to nitric oxide [56]. Abby et al. additionally proposed that this could be highly relevant for AOA as nitric oxide and oxygen are both central parts of their metabolism [52]. The high intracellular abundance observed here (Fig. 6) would strongly support this theory.

Another crucial difference is the presence of an F_420_:NADP oxidoreductase in AOA that is not readily found in *Mycobacterium*. From this observation, work from Abby et al. proposed that reduced F_420_ is directly produced from NADPH within AOA and then utilized by luciferase-like hydride transferases (LHHT) to correct damage done from the high amount of ROS [52] that is likely coming from energetic complexes and the use of ferredoxin as an electron carrier. The high protein abundance of the F_420_:NADP oxidoreductase (NVIE_027500; Fig. 5) and the LHHT orthogroup OG0000734 (NVIE_015060, Dataset S1) shown here compared to other identified F_420_ proteins would strongly support this hypothesis.

A direct and conserved link between NADPH and F_420_ additionally provides an opportunity for the balancing of redox pools within AOA. Nearly every organism relies on concentrations of differing intercellular redox pools to guide and regulate metabolism. In heterotrophs, this is achieved via the production of NADH and NADPH through catabolic pathways (glycolysis and TCA cycle) and anabolic pathways (oxidative pentose phosphate pathway that allosterically regulate key protein to guide the cell towards energy production or cell division [57]. Photoautotrophs also address this balance by resolving the need for high amounts of NADPH for carbon fixation by utilizing NADP+ as the terminal electron acceptor in photosystem I, thereby directly balancing carbon fixation with their bioenergetic activity. The lithoautotrophic metabolism of ammonia oxidizers does not allow for this flexibility. In AOA, if NADPH pools become too high, reduced ferredoxin cannot be quickly oxidized leading to a high amount of reactive oxygen species (ROS). The option of transferring electrons to F_420_ would allow the cell to adjust for this and potentially help to regulate metabolism.

### Evolutionary History Shapes Nitrification in Archaea and Bacteria

The model of electron flow presented here along with recent discoveries in both ammonia-oxidizing archaea and ammonia-oxidizing bacteria present the opportunity to compare ammonia oxidation in the two domains of life at a level of detail that was not possible before (Fig. 8).

**Figure 8.**
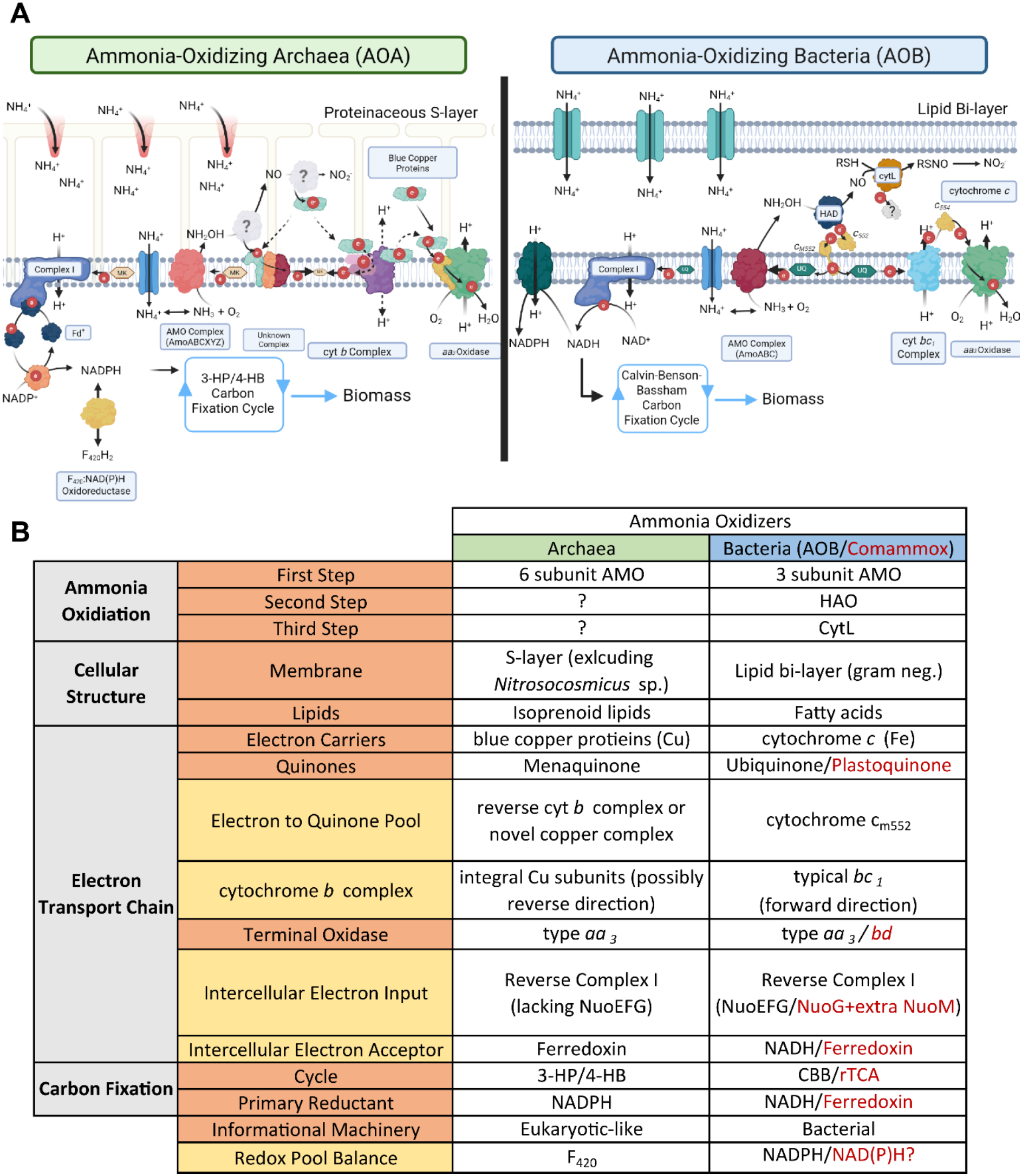
Comparison of metabolisms and key components in ammonia-oxidizing archaea and ammonia-oxidizing bacteria. **A.)** Models of metabolism in AOA and AOB (not including comammox). Electrons are represented by red dots. Abbreiviations: Fd, ferredoxing; MK, menaquinone; AMO, ammonia monooxygenase; 3-HP/4-HB, 3-hydroxypropionate/4-hydroxybutyrate; UQ, ubiquinone; RSH, low molecular weight thiols; RNSO, *S-*nitrosthiols. Created in BioRender. Hodgskiss, L. (2027) https://BioRender.com/1y4yv23. **B.)** List of differentiating qualities between archaea and bacteria that perform ammonia oxidation. In bacteria, qualities unique to comammox are colored in red. Processes colored yellow indicate differences highlighted from this study. Abbreviations: AMO, ammonia monooxygenase; HAO, hydroxylamine dehydrogenase; CytL, cytochrome P460; 3-HP/3-HB, 3-hyrdoxypropionate/4-hydroxybutyrate cycle; CBB, Calvin-Benson-Bassham Cycle; rTCA, reductive tricarboxylic acid cycle.

In AOA, ammonium is concentrated in the pseudo-periplasm via the S-layer [58] and transported into the cell [59] before the deprotonated form, ammonia, is converted to hydroxylamine [60] by the archaeal AMO containing six conserved subunits [21]. Hydroxylamine is then converted to nitrite by an unknown protein or proteins and electrons from the process are passed to blue copper proteins. Electrons are then either passed directly to the terminal oxidase or passed to the menaquinone [46] pool either by the reverse activity of cytochrome *b* complex or an unknown copper complex. Reduced menaquinones then feed the AMO or pass electrons to ferredoxin via reverse Complex I. Reduced ferredoxin quickly passes electrons to NADPH for carbon fixation via the 3-hydroxypropionate/4-hydroxybutyate cycle [18].

With respect to the archaeal ammonia oxidation process, nitric oxide has been implicated as a crucial intermediate [61, 62] leading to the early hypothesis that the highly abundant copper-containing nitrite reductase (Nirk) is playing a role in ammonia oxidation [61]. In this analysis the orthogroup for NirK (OG0000023) is erroneously found to be completely conserved. It has been previously demonstrated that Nirk is missing in multiple AOA species including the genus *Nitrosocaldus* [6, 7, 63]. It’s conservation in the present study is due to NirK being grouped with several multicopper oxidases. Previous analysis has clearly separated NirK from the multicopper oxidase family [28, 44], but the methods employed here are not able to catch these differences. For these reasons, Nirk is not considered to be part of the core AOA metabolism. Rather, NirK-containing species likely utilize it as an electron overflow pathway [64].

In AOB, ammonium enters the periplasm passively via porins in the outer membrane before being transported into the cell. Ammonia is then converted to hydroxylamine via the bacterial AMO consisting of three subunits. Hydroxylamine is then oxidized to nitric oxide by hydroxylamine dehydrogenase [65] which passes electrons directly to cytochrome *c_554_*, and then to membrane bound cytochrome *c_m552_*, which passes them directly to ubiquinone [49]. Ubiquinone can then introduce electrons to AMO, cytochrome *bc_1_,* or Complex I. Within the periplasm, nitric oxide is likely converted to nitrite by cytochrome P460 (CytL) through nitrosylation and subsequent hydrolysis of low molecular weight thiols [66], although the electron acceptor is not yet clarified. Electrons are introduced via a reverse Complex I reaction onto NADH which is the direct reductant for the Calvin-Benson cycle[67]. It should be noted that the direct reliance on NADH as a reductant in the Calvin-Benson cycle is an uncommon feature for AOB (the cycle in other organisms is typically NADPH dependent).

From these two comparisons, several distinct differences become obvious that have helped to shape ammonia oxidation in each domain. First, is the presence of an S-layer with isoprenoid lipids in AOA. This is a common feature of archaea, which lack the lipid bi-layer found in gram-negative bacteria such as AOB. The S-layer in AOA has been shown to act as a sieve for concentrating ammonium [58]. This has likely led to two important distinctions. Firstly, it concentrates ammonium in the pseudo-periplasm. This likely plays a role in the high affinity for ammonium/ammonia observed for whole cells in AOA [68, 69]. Even at low concentrations, ammonium is funneled to the pseudo-periplasm. Another possible consequence of this concentrating effect is a susceptibility to high ammonium concentrations when compared to AOB [70]. These two points hold true for all AOA with an S-layer. In support of these observations, the only known genus without an S-layer, *Nitrosocosmicus* [40], has both lower ammonium/ammonia affinities [69] and a higher tolerance for ammonia toxicity [70]. Other important factors regarding cellular affinity would be the activity of the AMO itself and the affinity of ammonium transporters as nitrification in AOA has been shown to be transport dependent [59]. However, it is worth noting that one ammonium transporter orthogroup (OG0000730) is found in all AOA except for the *Nitrosocosmicus* genus, closely aligning with the presence of the S-layer and suggesting a physiological relationship. The second important distinction with regards to an S-layer in AOA is that it may not as efficiently buffer the pseudo-periplasm from the environment and could have led to a differentiation of blue copper proteins among species in different environments.

The periplasm situation in AOB is entirely different. With a double lipid bi-layer, the periplasm is protected from the environment but ammonium must passively diffuse through the outer membrane. Consequently, AOB have a lower cellular affinity and a higher resistance to ammonium concentrations in the environment. This protected space is also likely why the critical iron based cytochromes are conserved and even found in operons with hydroxylamine dehydrogenase. I.e., with a consistent environment, diversification of electron carriers was not required.

A second critical difference is the use of cytochrome *c* and ubiquinone in AOB and blue copper proteins and menaquinone in AOA. Aside from dictating different metal dependencies, this evolutionary selection also has important energetic implications. In AOB, the transfer from low potential cytochromes to ubiquinone is more energetically favorable and may be coupled to the activity of hydroxylamine dehydrogenase [49]. In AOA, however, high potential blue copper proteins transferring to menaquinone seems very unlikely to be energetically favorable and may require an input of energy, possibly from the pmf. However, this will remain speculative until blue copper proteins from AOA are studied in more detail.

The third and final difference that will be discussed here is the differing reducing equivalent pools that are largely dictated by the respective carbon fixation cycles and Complex I. In bacteria, the presence of subunits NuoEFG allow electrons to be directly transferred to NADH and has a Calvin cycle that is adapted to using NADH. Any buildup of this reductant would very likely lead to a large amount of ROS from the inefficient transfer of electrons from Complex I. AOB solve this through an uncommon but conserved transhydrogenase that can readily convert excess NADH to NADPH through use of the pmf.

Alternatively, no known archaea utilize the Calvin cycle for carbon fixation. While there are a variety of other options, AOA utilize an efficient version of the 3-hydroxypropionate/4-hydroxybutyrate cycle which relies heavily on NADPH [18]. As almost all archaea are also lacking the subunits NuoEFG, AOA directly transfer to a ferredoxin before making the transfer to NADPH. In the event of a buildup of this reductant, AOA do not rely on an interconversion between NADPH and NADH to balance redox pools. This is very likely because an accumulation of NADH would lead to inhibition of Hbd, a critical enzyme in the carbon fixation cycle[18]. Rather, AOA address potential accumulations of NADPH through an F_420_:NADP oxidoreductase that can redirect electrons from the NADPH pool to F_420_ as needed and likely serves the duel purpose of supplying reduced F_420_ for luciferase-like monooxygenase enzymes and detoxification activity to correct oxidative damage.

All of these components (cell surface, electron carriers, carbon fixation cycles, and Complex I) are largely characteristics of bacterial and archaeal domains, yet have meaningfully shaped the process of ammonia oxidation in AOA and AOB. It is clear that there are also important differences in the ammonia oxidation machinery itself as exemplified through the differing AMO structures and lack of homologous enzymes for the second step. However, even the AMO shows signs of influence from each domain as bacteria exhibit clear three subunit polycistronic operons while archaea utilize a set of six conserved yet genomically dispersed genes [21]. Currently it is not possible to say what this means for the unknown second step in archaea, but it is likely that it also will be shaped by archaeal characteristics. Undoubtedly, these open questions need to be resolved to fully understand this pathway. However, a more holistic comparison between these two clades as presented here will help to shape the current understanding of ammonia oxidation.

## Conclusion

Ammonia-oxidizing archaea grow on energy extracted from ammonia oxidation by utilizing a diverse set of blue copper proteins that pass electrons through the membrane and onto ferredoxin before ultimately ending on NADPH. While conceptually similar to ammonia-oxidizing bacteria, many steps are shaped by characteristics of the respective domains of life. Many, if not all, of the proposed steps in archaea that are deduced here from BN-PAGE complexome analysis and functional genomics will need to be biochemically verified. Nevertheless, a model and clear comparison of both clades is essential for understanding what shapes their respective ecophysiological niches and how both domains can be controlled in unbalanced agricultural systems through the use of domain specific nitrification inhibitors. This work additionally highlights the stark differences that arose in bacteria and archaea that co-exist while relying on the same thermodynamically constrained metabolism and presents ammonia oxidation as a model for comparing metabolisms between the two domains of life.

## Acknowledgements

I thank Prof. Christa Schleper and Dr. Melina Kerou of the University of Vienna for very helpful discussions and interpretations of the analysis. I also thank Prof. Dr. Christa Schleper and the whole Unit of Archaea Biology and Evolution within the Department of Functional and Evolutionary Ecology at the University of Vienna for providing experimental resources and strains used in this work. I additionally thank Dr. Maximilian Dreer (formerly University of Vienna, currently Institut Pasteur) for his generous contribution of F_420_ images to this work. The computational results of this work have been achieved using the Life Science Compute Cluster (LiSC) of the University of Vienna.

## References

1. Rinke C et al. A standardized archaeal taxonomy for the Genome Taxonomy Database. Nat Microbiol 2021;6:946–959. 10.1038/s41564-021-00918-8

2. Brochier-Armanet C et al. Mesophilic Crenarchaeota: proposal for a third archaeal phylum, the Thaumarchaeota. Nature reviews Microbiology 2008;6:245–252. 10.1038/nrmicro1852

3. Leininger S et al. Archaea predominate among ammonia-oxidizing prokaryotes in soils. Nature 2006;442:806–809. 10.1038/nature04983

4. Nicol GW et al. The influence of soil pH on the diversity, abundance and transcriptional activity of ammonia oxidizing archaea and bacteria. Environ Microbiol 2008;10:2966–2978. 10.1111/j.1462-2920.2008.01701.x

5. Karner MB, DeLong EF, Karl DM. Archaeal dominance in the mesopelagic zone of the Pacific Ocean. Nature 2001;409:507–510. 10.1038/35054051

6. Abby SS et al. *Candidatus* Nitrosocaldus cavascurensis, an ammonia oxidizing, extremely thermophilic archaeon with a highly mobile genome. Frontiers in Microbiology 2018;9:28. 10.3389/fmicb.2018.00028

7. Daebeler A et al. Cultivation and genomic analysis of “*Candidatus* Nitrosocaldus islandicus,” an obligately thermophilic, ammonia-oxidizing Thaumarchaeon from a Hot Spring biofilm in Graendalur Valley, Iceland. Front Microbiol 2018;9. 10.3389/fmicb.2018.00193

8. Díez MM et al. Environmental distribution, physiology and genomic adaptations of arctic ammonia-oxidizing archaea. Front Microbiol 2026;17. 10.3389/fmicb.2026.1722591

9. Alves RJE et al. Nitrification rates in Arctic soils are associated with functionally distinct populations of ammonia-oxidizing archaea. ISME J ;7:1620–1631. 10.1038/ismej.2013.35

10. Mahnert A et al. Cultivation and molecular profiling reveal ammonia-oxidizing archaea as skin commensals. ISME J 2026;wrag078. 10.1093/ismejo/wrag078

11. Erisman JW et al. Consequences of human modification of the global nitrogen cycle. Philos Trans R Soc Lond B Biol Sci 2013;368:20130116. https://doi-org.uaccess.univie.ac.at/10.1098/rstb.2013.0116

12. Hink L et al. The consequences of niche and physiological differentiation of archaeal and bacterial ammonia oxidisers for nitrous oxide emissions. ISME J 2018;12:1084–1093. 10.1038/s41396-017-0025-5

13. Prosser JI et al. Nitrous oxide production by ammonia oxidizers: Physiological diversity, niche differentiation and potential mitigation strategies. Global Change Biology 2020;26:103–118. 10.1111/gcb.14877

14. Stieglmeier M et al. Aerobic nitrous oxide production through N-nitrosating hybrid formation in ammonia-oxidizing archaea. ISME J 2014;8:1135–46. 10.1038/ismej.2013.220

15. Beeckman F et al. Enhancing agroecosystem nitrogen management: microbial insights for improved nitrification inhibition. Trends in Microbiology 2024;32:590–601. 10.1016/j.tim.2023.10.009

16. Kolovou M et al. Assessing the activity of different plant-derived molecules and potential biological nitrification inhibitors on a range of soil ammonia- and nitrite-oxidizing strains. Applied and Environmental Microbiology 2023;89:e01380–23. 10.1128/aem.01380-23

17. Könneke M et al. Isolation of an autotrophic ammonia-oxidizing marine archaeon. Nature 2005;437:543–546. 10.1038/nature03911

18. Könneke M et al. Ammonia-oxidizing archaea use the most energy-efficient aerobic pathway for CO_2_ fixation. Proc Natl Acad Sci USA 2014;111:8239–8244. 10.1073/pnas.1402028111

19. Tourna M et al. *Nitrososphaera viennensis*, an ammonia oxidizing archaeon from soil. Proc Natl Acad Sci USA 2011;108:8420–8425. 10.1073/pnas.1013488108

20. Stieglmeier M et al. *Nitrososphaera viennensis* gen. nov., sp. nov., an aerobic and mesophilic, ammonia-oxidizing archaeon from soil and a member of the archaeal phylum *Thaumarchaeota*. Int J Syst Evol Microbiol 2014;64:2738–2752. 10.1099/ijs.0.063172-0

21. Hodgskiss LH et al. Unexpected complexity of the ammonia monooxygenase in archaea. ISME J 2023;17:588–599. 10.1038/s41396-023-01367-3

22. R Core Team (2025). R: A language and environment for statistical computing. 2025. R Foundation for Statistical Computing, Vienna, Austria, 2025.

23. Emms DM, Kelly S. OrthoFinder: phylogenetic orthology inference for comparative genomics. Genome Biol 2019;20:238. 10.1186/s13059-019-1832-y

24. Emms DM et al. OrthoFinder: improved phylogenetic orthology inference with enhanced accuracy and scalability. Nat Methods 2026;23:1327–1333. 10.1038/s41592-026-03126-6

25. Emms DM, Kelly S. STAG: Species Tree Inference from All Genes. 2018;267914. 10.1101/267914

26. Emms DM, Kelly S. STRIDE: Species Tree Root Inference from Gene Duplication Events. Mol Biol Evol 2017;34:3267–3278. 10.1093/molbev/msx259

27. Dalkidis D et al. Common nitrification inhibitors exhibit distinct mechanisms on the ammonia-oxidizing archaeon *Nitrososphaera viennensis*. Environmental Science & Technology 2026;60:28765–28780. 10.1021/acs.est.6c08773

28. Dreer M et al. Biofilm lifestyle across different lineages of ammonia-oxidizing archaea. ISME J 2025;19:wraf182. 10.1093/ismejo/wraf182

29. Reyes C et al. Genome wide transcriptomic analysis of the soil ammonia oxidizing archaeon *Nitrososphaera viennensis* upon exposure to copper limitation. ISME J 2020;14:2659–2674. 10.1038/s41396-020-0715-2

30. Cho CH et al. Emergence of histone-based chromatin complexity in Asgard archaea. 2026. 10.64898/2026.07.02.735847

31. Hodgskiss LH et al. Metabolic response of a chemolithoautotrophic archaeon to carbon limitation. mSystems 2025;10:e00732–25. 10.1128/msystems.00732-25

32. Blum M et al. The InterPro protein families and domains database: 20 years on. Nucleic Acids Res 2021;49:D344–D354. 10.1093/nar/gkaa977

33. Jones P et al. InterProScan 5: genome-scale protein function classification. Bioinformatics 2014;30:1236–1240. 10.1093/bioinformatics/btu031

34. Käll L, Krogh A, Sonnhammer ELL. A combined transmembrane topology and signal peptide prediction method. Journal of Molecular Biology 2004;338:1027–1036. 10.1016/j.jmb.2004.03.016

35. Teufel F et al. SignalP 6.0 predicts all five types of signal peptides using protein language models. Nat Biotechnol 2022;40:1023–1025. 10.1038/s41587-021-01156-3

36. Lehtovirta-Morley LE et al. Isolation of ‘*Candidatus* Nitrosocosmicus franklandus’, a novel ureolytic soil archaeal ammonia oxidiser with tolerance to high ammonia concentration. FEMS Microbiol Ecol 2016;92:fiw057. 10.1093/femsec/fiw057

37. Lehtovirta-Morley LE et al. Nitrosotalea devaniterrae gen. nov., sp. nov. and Nitrosotalea sinensis sp. nov., two acidophilic ammonia oxidising archaea isolated from acidic soil, and proposal of the new order Nitrosotaleales ord. nov. within the class Nitrososphaeria of the phylum Nitrososphaerota. International Journal of Systematic and Evolutionary Microbiology 2024;74. 10.1099/ijsem.0.006387

38. Bayer B et al. *Nitrosopumilus adriaticus* sp. nov. and *Nitrosopumilus piranensis* sp. nov., two ammonia-oxidizing archaea from the Adriatic Sea and members of the class Nitrososphaeria. Microbiology Society 2019;69.

39. Alves RJE et al. Ammonia oxidation by the Arctic terrestrial Thaumarchaeote *Candidatus* Nitrosocosmicus arcticus Is stimulated by increasing temperatures. Front Microbiol 2019;10. 10.3389/fmicb.2019.01571

40. Han S et al. Adaptive traits of *Nitrosocosmicus* clade ammonia-oxidizing archaea. mBio 2024;15:e02169–24. 10.1128/mbio.02169-24

41. Offre P et al. Variability of the transporter gene complement in ammonia-oxidizing archaea. Trends in Microbiology 2014;22:665–675. 10.1016/j.tim.2014.07.007

42. Walker CB et al. *Nitrosopumilus maritimus* genome reveals unique mechanisms for nitrification and autotrophy in globally distributed marine crenarchaea. Proc Natl Acad Sci USA 2010;107:8818–8823. 10.1073/pnas.0913533107

43. Bäumer S et al. The F420H2 Dehydrogenase fromMethanosarcina mazei Is a Redox-driven Proton Pump Closely Related to NADH Dehydrogenases *. Journal of Biological Chemistry 2000;275:17968–17973. 10.1074/jbc.M000650200

44. Kerou M et al. Proteomics and comparative genomics of *Nitrososphaera viennensis* reveal the core genome and adaptations of archaeal ammonia oxidizers. Proc Natl Acad Sci USA 2016;113:E7937–E7946. 10.1073/pnas.1601212113

45. Spang A et al. The genome of the ammonia-oxidizing *Candidatus* Nitrososphaera gargensis: insights into metabolic versatility and environmental adaptations. Environmental Microbiology 2012;14:3122–3145. 10.1111/j.1462-2920.2012.02893.x

46. Elling FJ et al. Respiratory quinones in Archaea: Phylogenetic distribution and application as biomarkers in the marine environment. Environmental Microbiology 2016;18:692–707. 10.1111/1462-2920.13086

47. Dehabadi MH, Irani M, Ryde U. Predicting Reduction Potentials of Blue Copper Proteins Using Quantum Mechanical Calculations. Inorg Chem 2025;64:3917–3929. 10.1021/acs.inorgchem.4c05183

48. Elbehti A, Brasseur G, Lemesle-Meunier D. First evidence for existence of an uphill electron transfer through the bc1 and NADH-Q oxidoreductase complexes of the acidophilic obligate chemolithotrophic ferrous ion-oxidizing bacterium Thiobacillus ferrooxidans. Journal of Bacteriology 2000;182:3602–3606. 10.1128/JB.182.12.3602-3606.2000

49. Whittaker M et al. Electron transfer during the oxidation of ammonia by the chemolithotrophic bacterium Nitrosomonas europaea. Biochimica et Biophysica Acta (BBA) - Bioenergetics 2000;1459:346–355. 10.1016/S0005-2728(00)00171-7

50. Friedrich T, Scheide D. The respiratory complex I of bacteria, archaea and eukarya and its module common with membrane-bound multisubunit hydrogenases. Federation of European Biochemical Societies 2000.

51. Bale NJ et al. Unusual Plastoquinones in Non-Phototrophic Nitrifying Bacteria. Environmental Microbiology Reports 2025;17:e70174. 10.1111/1758-2229.70174

52. Abby SS, Kerou M, Schleper C. Ancestral reconstructions decipher major adaptations of ammonia-oxidizing archaea upon radiation into moderate terrestrial and marine environments. mBio 2020;**11**:10.1128/mbio.02371-20. 10.1128/mbio.02371-20

53. Greening C, et al. Physiology, Biochemistry, and Applications of F420- and Fo-Dependent Redox Reactions. Microbiology and molecular biology reviews : MMBR 2016;80:451–93. 10.1128/MMBR.00070-15

54. Ney B et al. The methanogenic redox cofactor F420 is widely synthesized by aerobic soil bacteria. ISME J 2017;11:125–137. 10.1038/ismej.2016.100

55. Selengut JD, Haft DH. Unexpected Abundance of Coenzyme F_420_ -Dependent Enzymes in *Mycobacterium tuberculosis* and Other Actinobacteria. J Bacteriol 2010;192:5788–5798. 10.1128/JB.00425-10

56. Purwantini E, Mukhopadhyay B. Conversion of NO2 to NO by reduced coenzyme F420 protects mycobacteria from nitrosative damage. Proceedings of the National Academy of Sciences 2009;106:6333–6338. 10.1073/pnas.0812883106

57. Spaans SK et al. NADPH-generating systems in bacteria and archaea. Frontiers in microbiology 2015;6:742. 10.3389/fmicb.2015.00742

58. von Kügelgen A et al. Membraneless channels sieve cations in ammonia-oxidizing marine archaea. Nature 2024;630:230–236. 10.1038/s41586-024-07462-5

59. Qin W et al. Ammonia-oxidizing bacteria and archaea exhibit differential nitrogen source preferences. Nat Microbiol 2024;9:524–536. https://doi.org/uaccess.univie.ac.at/10.1038/s41564-023-01593-7

60. Vajrala N et al. Hydroxylamine as an intermediate in ammonia oxidation by globally abundant marine archaea. Proc Natl Acad Sci USA 2013;110:1006–1011. 10.1073/pnas.1214272110

61. Kozlowski JA et al. Pathways and key intermediates required for obligate aerobic ammonia-dependent chemolithotrophy in bacteria and Thaumarchaeota. ISME J 2016;10:1836–1845. 10.1038/ismej.2016.2

62. Sauder LA, Ross AA, Neufeld JD. Nitric oxide scavengers differentially inhibit ammonia oxidation in ammonia-oxidizing archaea and bacteria. FEMS Microbiology Letters 2016;363:fnw052. 10.1093/femsle/fnw052

63. Luo Z-H et al. Genomic insights of “Candidatus Nitrosocaldaceae” based on nine new metagenome-assembled genomes, including “Candidatus Nitrosothermus” gen nov. and two new species of “Candidatus Nitrosocaldus”. Frontiers in Microbiology 2021;11:608832. 10.3389/fmicb.2020.608832

64. Pribasnig T, Schleper C, Hodgskiss LH. Oxygen production as an electron overflow pathway in ammonia-oxidizing archaea. Sci Adv 2026;12:eaee5234. 10.1126/sciadv.aee5234

65. Caranto JD, Lancaster KM. Nitric oxide is an obligate bacterial nitrification intermediate produced by hydroxylamine oxidoreductase. Proceedings of the National Academy of Sciences 2017;114:8217–8222. 10.1073/PNAS.1704504114

66. Voland RW et al. Sulfur Nitrosylation by Cytochrome P460 Can Complete the Catabolic Primary Metabolism of Ammonia Oxidizing Bacteria. 2026. 10.26434/chemrxiv.15012216/v1

67. Corregido MC et al. New pieces to the carbon metabolism puzzle of Nitrosomonas europaea: Kinetic characterization of glyceraldehyde-3 phosphate and succinate semialdehyde dehydrogenases. Biochimie 2019;158:238–245. 10.1016/j.biochi.2019.01.013

68. Kits KD et al. Kinetic analysis of a complete nitrifier reveals an oligotrophic lifestyle. Nature 2017;549:269–272. 10.1038/nature23679

69. Jung M-Y et al. Ammonia-oxidizing archaea possess a wide range of cellular ammonia affinities. ISME J 2022;16:272–283. 10.1038/s41396-021-01064-z

70. Liu L et al. Production and excretion of polyamines to tolerate high ammonia, a case study on soil ammonia-oxidizing archaeon “*Candidatus* Nitrosocosmicus agrestis”. mSystems 2021;6. 10.1128/msystems.01003-20

